# Slow-oscillation phase gates the recruitment of stereotyped cortical responses during human deep sleep

**DOI:** 10.64898/2026.12.11.770779

**Authors:** F. Salfi, D. Corigliano, G. Amicucci, M. Ferrara

**Author notes:** Corresponding authors: Dr. Federico Salfi, Ph.D.,; Prof. Michele Ferrara, Ph.D., Department of Biotechnological and Applied Clinical Sciences, University of L’Aquila, Via Vetoio, 67100 L’Aquila (AQ), Italy.

## Abstract

Endogenous brain oscillations organize neuronal activity in time, yet whether their phase governs the recruitment or expression of sensory-evoked cortical responses remains unresolved. Here, we prospectively delivered single auditory stimuli at four randomly interleaved phases of slow oscillations during deep sleep in 26 healthy adults. The stimulation-induced increase in slow-wave probability varied more than fourfold across the oscillatory cycle, reaching its maximum shortly after the positive peak. Despite pronounced phase differences in evoked potentials, individual cortical responses exhibited broadly conserved morphology. Once recruited, slow waves showed a similar propensity to initiate a subsequent oscillatory cycle across stimulation phases. Furthermore, slow-wave recruitment largely accounted for the phase dependence of spindle-band enhancement, suggesting a mechanistic contribution of the instantaneous cortical state to thalamocortical dynamics. These findings identify phase-dependent response recruitment as a principle through which endogenous brain oscillations regulate sensory responsiveness and shape subsequent oscillatory activity.

## Introduction

The possibility of non-invasively influencing the neurophysiological dynamics of sleep has made auditory stimulation a prominent approach to sleep neuromodulation. Much of the scientific interest in this technique derives from its ability to modulate cortical slow oscillations (SOs) and their coordination with thalamocortical spindles, two closely interrelated rhythms implicated in memory consolidation during non-rapid eye movement (NREM) sleep [1, 2]. In 2013, Ngo et al. [3] showed that brief sounds synchronized with SO up-states enhanced slow oscillatory activity, phase-coupled spindles, and overnight declarative memory retention. These findings established a practical way to interact with sleep rhythms through precisely timed sensory input. Commonly described as closed-loop acoustic stimulation [4], here we use the term phase-targeted auditory stimulation (PTAS) [5] to specify the timing principle without conflating phase targeting with feedback-based control [6].

Although PTAS is designed to synchronize sound delivery with a specific SO phase, the extent to which the targeted phase shapes the cortical response to an individual sound remains unsettled. Ngo et al. [3] found that *in-phase* stimulation enhanced SO activity whereas *out-of-phase* stimulation did not, but the protocols also differed in the interval between successive sounds. Retrospective analyses subsequently identified maximal slow-wave and spindle responses near the SO positive peak, but uneven phase sampling limited comparisons across the cycle [7]. Conversely, Leach et al. [8] found no significant up/down differences in early evoked potentials, slow-wave activity, or spindle-band responses across counterbalanced nights in the same participants. Increased and comparable K-complex occurrence at either phase after longer stimulation-free intervals [9] further informed a *dual-process model*: sufficiently separated sounds evoke largely phase-independent K-complexes, whereas rapid trains produce more local, phase-specific modulation [10].

On the other hand, retrospective analyses of 133 adolescents receiving tones at random intervals of 15–30 s found that stimulations during the positive SO half-wave were more often followed by a slow oscillation, and by greater subsequent slow-wave activity, than tones delivered during the negative half-wave [11]. Analysis of the same dataset across the phase continuum identified maximal responses near the positive peak [12], supporting phase sensitivity even for widely separated sounds.

Across these studies, however, retrospective phase assignment, uneven sampling of the cycle, and comparisons across nights or small participant samples leave different sources of variability intertwined. Prospectively interleaving multiple phase targets within the same night offers a complementary way to examine phase effects while holding the stimulation protocol and recording context constant. Implementing such a comparison requires algorithms that can flexibly target different phases of the SO cycle, and predictive sine-fitting approaches could offer this flexibility by modeling the ongoing oscillation, allowing sounds to be directed, in principle, to any desired phase [13, 14].

A related question concerns what an enhanced response actually represents. Although stimulation effects are commonly described as boosting SO amplitude or activity [3], Davis et al. [15] documented auditory evoked K-complexes in 1939. Conceptualized as a reactive slow wave [16], the K-complex shares the N550–P900 sequence elicited by PTAS, including down-phase stimulation [8]. Ngo et al. [3] themselves acknowledged the K-complex resemblance and the difficulty of distinguishing elicited activity from changes in ongoing oscillations. A larger average response may therefore reflect stronger individual waves, more frequent recruitment, or both.

Classical K-complex research provides a specific reason to distinguish these possibilities. Bastien and Campbell [17] found that stimulus intensity and rise-and-fall time altered the probability of eliciting a K-complex, while the amplitude of its principal components remained stable across conditions, leading them to interpret the N550–P900 complex as an all-or-none response. Whether an analogous distinction applies to stimulation delivered at different SO phases remains unresolved, partly because auditory stimulation effects are routinely characterized using event-related potentials (ERPs) [4]. Although this approach captures the average cortical response, it combines trials with and without a detectable response, making ERP amplitude dependent on response occurrence, individual-wave amplitude, and temporal consistency. Complementing this conventional approach with event-level detection and morphological characterization can distinguish changes in the likelihood of recruiting a slow wave from changes in the properties of the recruited wave. Separating response recruitment from response expression also provides a framework for examining what follows the initial wave. A late slow wave may continue an earlier response or occur in a trial without an early wave; its overall occurrence therefore does not directly quantify the continuation of an evoked sequence. Examining recurrence conditional on an initial wave can help determine whether stimulation phase influences the initiation of a response, its subsequent dynamics, or both. Similarly, because spindles preferentially accompany SO up-states and stimulation-related sigma activity follows the initial negative deflection [3, 8], phase differences in spindle enhancement may partly reflect early-wave recruitment probability. Addressing both questions requires sufficient separation between sounds to observe the initial response, subsequent slow waves, and associated sigma activity without further stimulation. In paired-click protocols and other procedures using short interstimulus intervals, subsequent sounds may overlap with these processes, complicating the characterization of the response to an individual stimulus [3, 7, 8]. Combining prospective phase targeting with more widely spaced single sounds allows these dynamics to be examined without the additional influence of a subsequent auditory stimulus.

To clarify how stimulation timing shapes the recruitment, expression, and subsequent dynamics of the cortical response, we investigated PTAS in 26 healthy young adults sleeping at home, using a predictive sine-fitting algorithm operating on the EEG signal from a previously validated wearable headband configuration [18]. Single pink-noise bursts were delivered at four randomly interleaved targets corresponding to the cardinal SO phases (i.e., the down-state trough, down-to-up zero crossing, up-state peak, and up-to-down zero crossing) with a minimum interval of 4 s between stimuli. Analyses focused on N3 sleep and compared stimulation events with unstimulated events from the same recordings. Our first aim was to establish whether cortical responsiveness to individual sounds varies across the SO cycle despite temporal separation between successive stimuli. Drawing on classical evidence for the all-or-none nature of the evoked K-complex, we examined the possibility that phase-dependent differences in the average cortical response primarily reflect changes in response recruitment rather than in the morphology of individual slow waves. We further asked whether stimulation phase shapes not only the initiation of the cortical response but also its propensity to develop into a subsequent oscillatory cycle. Finally, given the temporal relationship between slow waves and spindles, we investigated whether differences in early-wave recruitment could account, at least in part, for the phase dependence of spindle-band enhancement.

## Methods

### Participants and procedure

Twenty-six healthy young adults (mean age ± SD, 23.19 ± 2.42 years; 17 women) participated in the study. Participants were eligible if they slept alone, reported a habitual sleep duration of 7–9 h, typically went to bed between 23:00 and 00:30, and reported no hearing impairment. Exclusion criteria were current medication use, a history of neurological or psychiatric disorders, poor subjective sleep quality, or clinically relevant insomnia symptoms. Sleep quality and insomnia symptoms were assessed using the validated Italian versions of the Pittsburgh Sleep Quality Index (PSQI) [19] and Insomnia Severity Index (ISI) [20], with eligibility requiring PSQI ≤ 5 and ISI ≤ 7. All participants provided written informed consent. The study was approved by the Internal Review Board of the University of L’Aquila (n. 01292, 2022) and conducted in accordance with the Declaration of Helsinki.

On the experimental day, participants attended a brief training session at the laboratory. An experimenter demonstrated the recording and stimulation equipment, explained the procedure, and provided the complete equipment kit, consumables, and a step-by-step guide for home setup. Participants were instructed to abstain from alcohol and caffeinated or other stimulant beverages during the evening of the experimental night and to maintain their habitual sleep schedule. No fixed morning wake-up time, alarm, or maximum time in bed was imposed.

Participants subsequently completed one unsupervised overnight session in their own homes. At bedtime, they applied the electrodes, positioned the laptop and speakers, launched the software, and checked signal quality following the guide. EEG recording began at lights-off. Thereafter, phase prediction, stimulus scheduling, and stimulation eligibility checks operated automatically, without overnight intervention. In the morning, participants stopped the recording and returned the equipment as scheduled.

### Sleep EEG recording and stimulation setup

Sleep EEG was acquired at 256 Hz using a ZMax wearable system (Hypnodyne Corp., Bulgaria), with two frontal derivations (Fpz–M1 and AF8–M1). The device was customized following our previously validated approach, replacing its default frontal reference with a common left-mastoid reference through adapted electrode connections [18]. This configuration supported the polarity interpretation required for PTAS by eliminating the contribution of frontal activity at the reference, which can alter the polarity and morphology of signals recorded using the native fronto-frontal montage. In our previous validation study adopting the same recording approach, ensemble-based automated staging of the ZMax signal achieved a night-level mean accuracy (± SD) of 88.83 ± 2.84% and a Cohen’s κ of 0.84 ± 0.05 against consensus staging by two independent experts using the co-recorded PSG, with N3 classification achieving an F1 score of 89.53 ± 5.06%. Slow-wave and spindle measures also showed strong correspondence with the frontal PSG derivation (all Pearson’s r ≥ 0.90), with closely similar average waveforms.

EEG data were streamed wirelessly through the ZMax proprietary low-latency radio link to a USB receiver connected to a study laptop (MSI Prestige A11SC), positioned on a bedside table. The incoming raw Fpz–M1 signal was processed in real time by the Phase-Locker AddIn within EventIDE software (Okazolab, The Netherlands). The frequency range of interest was set to 0.5–1.5 Hz to target sleep SOs.

The Phase-Locker estimates upcoming target-phase times by fitting a sinusoidal model to the recent EEG signal and extrapolating the fitted oscillation forward in time. The controller maintained a moving 4-s analysis window, with the fitting segment aligned to its most recent edge and spanning 1.5 cycles of the central frequency of the selected range. The forecast horizon was likewise set to 1.5 cycles. Predictions were accepted only when the correlation between the fitted model and the input signal was ≥ 0.85 and the predicted target-phase time fell within a future interval of 20–40 ms. This interval accommodated the acquisition and processing delay, for which preliminary hardware testing yielded a lag of ∼10 ms.

Four nominal SO phases were targeted: the negative-to-positive zero crossing (Down-to-up, 0°), positive peak (Up-peak, 90°), positive-to-negative zero crossing (Up-to-down, 180°), and negative trough (Down-trough, 270°), randomly interleaved throughout the night. A minimum interval of 4 s between successive stimuli was enforced. Two additional eligibility rules restricted stimulation. First, stimulus delivery was disabled during the first 20 min after lights-off and after 6 h from recording onset. Second, a rolling event-density criterion required at least three previous qualifying detection attempts within the 120 s preceding the current candidate event, corresponding to four attempts including the current event. Attempts contributed to this history regardless of whether they resulted in sound delivery. This criterion was intended to favour sustained SO activity and reduce triggering by isolated ocular or other artifacts resembling SOs, serving as an online proxy for sustained NREM activity.

Auditory stimuli consisted of 50-ms pink-noise bursts delivered through two mains-powered Logitech Z200 speakers connected to the laptop through its 3.5-mm audio output. The speakers were positioned symmetrically on either side of the bed at ear height. Playback level was adjusted to 45 dB(A), measured with a digital sound level meter (Tadeto SL720) positioned 1 m from the speaker.

Preliminary testing identified a 20-ms delay in the audio-output chain. To compensate, the programmed phase targets were advanced by 7°, approximating the phase progression occurring over 20 ms at 1 Hz. For offline analyses, stimulus markers were shifted forward by five EEG samples to align them with the estimated acoustic onset. Phase-matched silent control events (Sham) were subsequently generated offline by reapplying the detector to the recorded EEG at the same nominal SO phases (see “EEG preprocessing and event selection” section) and applying the same five-sample forward shift to the resulting markers.

### Sleep staging and macrostructure

Whole-night recordings were automatically staged in 30-s epochs using both EEG derivations (Fpz–M1 and AF8–M1), and a probability-based ensemble of four automatic scorers [18]: U-Sleep [21], DeepResNet [22], SleepTransformer [23], and YASA [24]. U-Sleep, DeepResNet, and SleepTransformer used the NSRR-2024 weights [25]. Each scorer was applied separately to each channel, yielding eight ensemble members per epoch. The consensus hypnogram was obtained by averaging the five-class probabilities across contributing members and assigning the stage with the highest mean probability. Before ensembling, a signal-quality gate determined channel eligibility separately for each epoch, so that only channels usable at that time contributed to the consensus (Supplementary Methods S1, “Signal-quality screening for automated sleep staging”).

Sleep macrostructure was derived from the consensus hypnogram. Unscorable epochs were negligible (4.50 ± 12.27 per participant, corresponding to 0.48 ± 1.32% of recording time) and were excluded from stage counts but retained in total recording time. Measures included total sleep time (TST, min), sleep onset latency (SOL, min), wake after sleep onset (WASO, min), sleep efficiency (SE, calculated as TST/total recording time × 100), number of awakenings, and time spent in each sleep stage (in minutes and as a percentage of TST).

The resulting hypnogram was also used to assign every stimulation marker to a sleep stage, by mapping each trigger onset to the 30-s epoch containing it. This assignment was performed on the full pool of stimuli delivered during the nights, before any artifact screening or event selection.

### EEG preprocessing and event selection

Analyses of stimulus-related EEG responses were restricted to N3 sleep, which accounted for most stimulus deliveries (see “Sleep macrostructure, stimulus distribution, and targeting precision” section). This restriction provided a more homogeneous physiological context for evaluating phase-dependent responses and limited confounding by differences in ongoing neurophysiological state.

Before epoching, the whole-night Fpz recording was notch-filtered at 50 and 100 Hz and high-pass filtered at 0.30 Hz using zero-phase FIR filters implemented in *MNE-Python* [26]. All subsequent steps, including artifact screening and epoch extraction, used this continuous preprocessed signal. Stimulation events occurring during N3 were screened for artifacts within −3 to +3 s of each marker (Supplementary Methods S2, “Event-related artifact rejection”). This procedure removed 3.8% of N3 stimulation events overall (participant-level rejection rate, 4.3 ± 4.1%; mean ± SD). Phase-targeted sham events were generated offline by reapplying the detector to the same recordings at the four nominal SO phases, with the refractory constraint (minimum inter-stimulus interval of 4 s) removed. From this larger candidate pool, only events occurring during N3 and separated by at least 3 s from any delivered stimulus in either temporal direction were retained. Eligible sham events underwent the same artifact-screening procedure, with thresholds estimated separately for the sham condition. Artifact rejection removed 2.8% of eligible sham events overall (participant-level rejection rate, 3.2 ± 3.4%). The remaining sham events were matched one-to-one to stimulation events separately within each participant and phase target. Matching used the pre-trigger EEG waveform from −0.75 s to immediately before the marker, downsampled to 32 Hz. Optimal assignment using the Hungarian algorithm [27], as implemented in *SciPy* [28], minimized the total Euclidean distance between stimulation and sham waveforms, with each sham event used at most once. When fewer eligible sham events than stimulation events were available, stimulation events were randomly subsampled before assignment to match the available sham count. The final dataset comprised 11,076 events per condition, with identical counts for stimulation and sham within each participant and phase target by construction. The mean ± SD number of events per participant in each condition was 102.31 ± 38.35 for Down-trough, 109.77 ± 38.33 for Down-to-up, 104.38 ± 37.79 for Up-peak, and 109.54 ± 38.21 for Up-to-down.

### Targeting performance

SO phase was recomputed offline from Fpz–M1 at the latency-corrected stimulation markers and their matched sham markers, using the same estimator for both conditions. Analyses included the final set of selected N3 events described in the previous section. The continuous EEG was band-pass filtered using a zero-phase, Hamming-windowed sinc FIR filter (1,691 taps; half-amplitude cutoff frequencies, 0.25–1.75 Hz), encompassing the targeted 0.5–1.5 Hz SO range. Instantaneous phase was extracted from the Hilbert analytic signal [28] and rotated to define 0° as the negative-to-positive zero crossing, 90° as the positive peak, 180° as the positive-to-negative zero crossing, and 270° as the negative trough.

For each participant and phase target, the circular mean quantified the average phase reached, and the mean resultant length (*R*) quantified phase concentration. Group-level phase was summarized as the circular mean and circular SD of the participants’ mean directions, with each participant weighted equally. Targeting precision was summarized as the mean ± SD of the individual R values.

### Event-related potentials

ERP analyses focused on the interval from −3 to +3 s around each stimulation and sham marker in the preprocessed Fpz–M1 signal. Each epoch was baseline-corrected by subtracting its mean voltage from −3 to −2.5 s, an interval preceding the targeted SO to minimize its contribution to the baseline. Epochs were averaged separately for each participant, condition, and phase target, and grand-average waveforms were obtained by averaging the participant-level waveforms. Stimulation-minus-sham difference waveforms were calculated within each participant and target to account for ongoing phase-related SO activity.

Two components corresponding to the conventional N550 and P900 of the auditory evoked K-complex [8, 17] were quantified on the difference waveforms. The negative component was identified as the deepest negative local minimum between 250 and 850 ms, with local minima defined over ±6 samples. The positive component was identified among positive local maxima occurring between 100 ms after the negative peak and 1,300 ms after the marker. Among these candidates, we selected the earliest peak whose amplitude was no more than one noise standard deviation below the largest peak, with noise estimated as the standard deviation of the corresponding difference waveform from −2 to −0.5 s. This rule favored the earlier peak on a broad positive crest rather than a later, marginally higher fluctuation. All peak selections were visually inspected to verify their plausibility. Amplitudes of both components were entered into subsequent analyses as absolute values.

### Slow-wave response probability and morphology

Slow waves were detected during N2 and N3 sleep using YASA toolbox [24] through the *yasa.sw_detect* function on the continuous, preprocessed Fpz–M1 signal, with an effective analysis band of 0.3–2 Hz. Detection criteria were negative and positive half-wave durations of 0.20–1.50 s and 0.10–1.20 s, respectively, negative peak magnitudes of 50–500 µV, positive peak amplitudes of 10–350 µV, and peak-to-peak amplitudes of 75–1,000 µV. For each stimulation and sham marker, detected waves were assigned to the event when their negative peak occurred within 0–2 s after the marker. Occurrence probability was calculated in 50-ms bins as the proportion of events containing a detected negative peak in each bin, separately for each participant, condition, and phase target. Stimulation-minus-sham differences were expressed in percentage points (pp) to estimate the stimulation-related change in slow-wave occurrence relative to the unstimulated condition. Group-level time courses were obtained by averaging the participant-level estimates.

Three analysis windows were defined from the zero crossings of the stimulation-minus-sham ERP averaged across participants and the four phase targets: window 1 (W1), 0.25–0.70 s; W2, 0.70–1.40 s; and W3, 1.40–2.00 s. Boundaries were rounded from the observed crossings with the final boundary set at the end of the 2-s analysis interval. Within each window, occurrence probability was calculated as the proportion of events containing a detected slow wave, assigned according to its negative-peak latency. Participant-level stimulation-minus-sham differences were then used to compare the effect of phase target within each window.

Each stimulation and sham event was further classified according to the presence of a slow wave in the early (W1) and the late response window (W3). An early wave was termed the *first wave*, whereas a late wave was classified as a *second wave* when an early wave was also detected, or as a *late wave alone* when no early wave was detected. Recurrence probability, P(second wave | first), was calculated as the percentage of events containing a first wave that also contained a second wave. Separately, second-wave occurrence and late-wave-alone occurrence were expressed as percentages of all events. Their sum therefore equaled the total probability of late-wave occurrence in W3. All probabilities were calculated separately for each participant, condition, and phase target before averaging across participants. Stimulation-minus-sham differences were calculated for recurrence probability and for both components of late-wave occurrence and expressed in pp.

Finally, morphological features were extracted from the same YASA detection output for slow waves whose negative peak occurred within W1 (0.25–0.70 s), separately for each participant, condition, and phase target. Four measures were retained: negative- and positive-peak voltage (µV), wave duration (ms), and ascending slope (µV/s). Ascending slope was defined as |Vneg|/(tzero − tneg), where Vneg is the negative-peak voltage, tneg is its time, and tzero is the subsequent negative-to-positive zero crossing [29].

### Time-frequency analysis of spindle-band power

The selected stimulation and sham epochs were re-extracted from the continuous preprocessed EEG (Fpz) over −4.5 to +4.5 s to accommodate the wavelet kernel at the lowest analyzed frequency. Time-frequency decomposition was performed on individual trials using complex Morlet wavelets [26] from 2 to 30 Hz in 0.2-Hz steps, with the number of cycles increasing linearly from 3 at 2 Hz to 22.5 at 30 Hz to balance temporal and frequency resolution across the analyzed spectrum. The additional 1.5-s segments at each end were discarded after convolution, retaining the −3 to +3 s interval. Single-trial power was averaged separately for each participant, condition, and phase target, and then expressed as percentage change from its own frequency-specific baseline, calculated as the mean power over −3 to −2.5 s. Stimulation-minus-sham maps were then calculated within each participant and target to account for background oscillatory activity, and averaged across participants for visualization. Spindle-band (sigma) power was quantified by averaging the differential maps across 11–16 Hz, yielding a time course for each participant and target. A common analysis window was defined from the time course averaged with equal weight across targets within each participant and then across participants, as the full width at half maximum of sigma peak between 0 and 2.5 s, yielding an interval of 723–1,373 ms. Each participant’s sigma time course was averaged over this interval separately for each target for subsequent analyses.

### Statistical analysis

Phase-target effects on participant-level outcomes were assessed using linear mixed-effects models, fitted with *statsmodels* [30], with phase target as a categorical fixed effect and a participant-specific random intercept. Models were estimated using restricted maximum likelihood, with omnibus effects evaluated by likelihood-ratio tests comparing full and reduced models refitted using maximum likelihood. When the omnibus effect was significant, pairwise comparisons between targets were obtained as linear contrasts of the fixed effects, with standard errors derived from the model covariance matrix, tested with two-sided t tests, and corrected with the Holm–Bonferroni procedure [31] separately for each outcome. Statistical significance was set at *p* < 0.05.

ERP amplitudes were analyzed separately for the negative and positive components using the same model structure. The dependent variables were the absolute peak amplitudes extracted from each participant’s stimulation-minus-sham waveform at each phase target.

Phase-target effects on occurrence probability within W1, W2, and W3 were then assessed using separate mixed-effects models of the participant-level stimulation-minus-sham differences, with Holm correction applied within each window.

Recurrence probability, P(second wave | first), was analyzed using separate mixed-effects models for stimulation, sham, and their within-participant differences. The stimulation analysis was designated as the primary recurrence comparison because conditioning on a first wave did not preserve the original matching between conditions and yielded smaller denominators in sham. One participant had no first waves at the Up-peak target in sham; this cell was excluded from the sham and differential recurrence models, which therefore included 103 observations each. Phase-target effects on second-wave occurrence and late-wave-alone occurrence, both expressed relative to all events, were assessed using the same model structure on their stimulation-minus-sham differences. The overall stimulation–sham difference in recurrence probability was estimated from the differential model with phase target coded as sum-to-zero contrasts, and tested against zero with a likelihood-ratio test.

Slow-wave morphology was analyzed at the individual-wave level with linear mixed-effects models fitted in R using *lme4* [32] and *lmerTest* [33], separately for negative-peak voltage, positive-peak voltage, duration, and ascending slope. Each model included condition, phase target, and their interaction as fixed effects, a participant-specific random intercept and random slope for condition, and a random intercept for each participant × condition × target cell. The condition × target interaction tested whether stimulation-related differences in morphology varied across phase targets. Main effects of condition and the condition × target interaction were tested with likelihood-ratio tests (sum-to-zero coding), with estimates of the condition effect obtained from the marginal means computed with *emmeans* [34].

The relationship between estimated phase at the marker and early-wave occurrence was examined using a harmonic linear probability model containing sine and cosine terms for the first two harmonics. Models were fitted by ordinary least squares to individual events, separately for each participant and condition. Fitted stimulation and sham probability curves were subtracted within participant and then averaged across participants with equal weight. Pointwise 95% t-based confidence intervals were calculated across participant-level curves. Empirical probabilities were also calculated in 20° phase bins for visualization, using the same within-participant subtraction and subsequent averaging. The optimal and least effective phases were defined as the maximum and minimum of the group-average difference curve on a 1° grid. Their 95% confidence intervals were estimated using 5,000 participant-level bootstrap resamples, recalculating the group curve and its extrema in each resample and obtaining percentile intervals from angular deviations around the circular mean of the bootstrap estimates.

Phase-target effects on differential sigma power averaged over the previously defined analysis window were assessed using the participant-level mixed-effects model and pairwise comparisons described above.

Finally, a mediation analysis examined whether early-wave response probability statistically accounted for the association between phase target and sigma power. Phase target was the categorical predictor, differential W1 occurrence probability was the mediator, and differential sigma power was the outcome. Three mixed-effects models with participant-specific random intercepts were fitted to the 104 participant × target observations: mediator as a function of target (path *a*), outcome as a function of target (total effect, *c*), and outcome as a function of target and mediator (direct effect, *c′*, and mediator association, *b*). In the third model, the mediator was decomposed into each participant’s mean across targets and the deviation from that mean, entered as separate predictors to distinguish between-participant and within-participant associations. The within-participant coefficient was used for path *b* to align the mediation analysis with the repeated-measures design and separate the association of interest from differences in overall responsiveness between participants. Indirect effects were calculated as *a* × *b* for each target relative to Down-trough. Omnibus target effects on the mediator and outcome were evaluated using likelihood-ratio tests of models fitted by maximum likelihood. Uncertainty was assessed using 5,000 bootstrap resamples of participants, retaining all four target observations from each sampled participant and refitting the models in each resample. The within-participant mediator coefficient was reported with a 95% percentile bootstrap confidence interval. Two-sided bootstrap *p* values were calculated for this coefficient and the three indirect effects relative to Down-trough, with Holm correction applied to the latter. The reduction in between-target dispersion in sigma power was calculated as one minus the ratio of the between-target sums of squares of the direct and total effect estimates across the four targets, with a 95% percentile bootstrap confidence interval and a two-sided bootstrap *p*.

## Results

### Sleep macrostructure, stimulus distribution, and targeting precision

Sleep macrostructure of the overall sample is reported in Table 1.

**Table 1.**
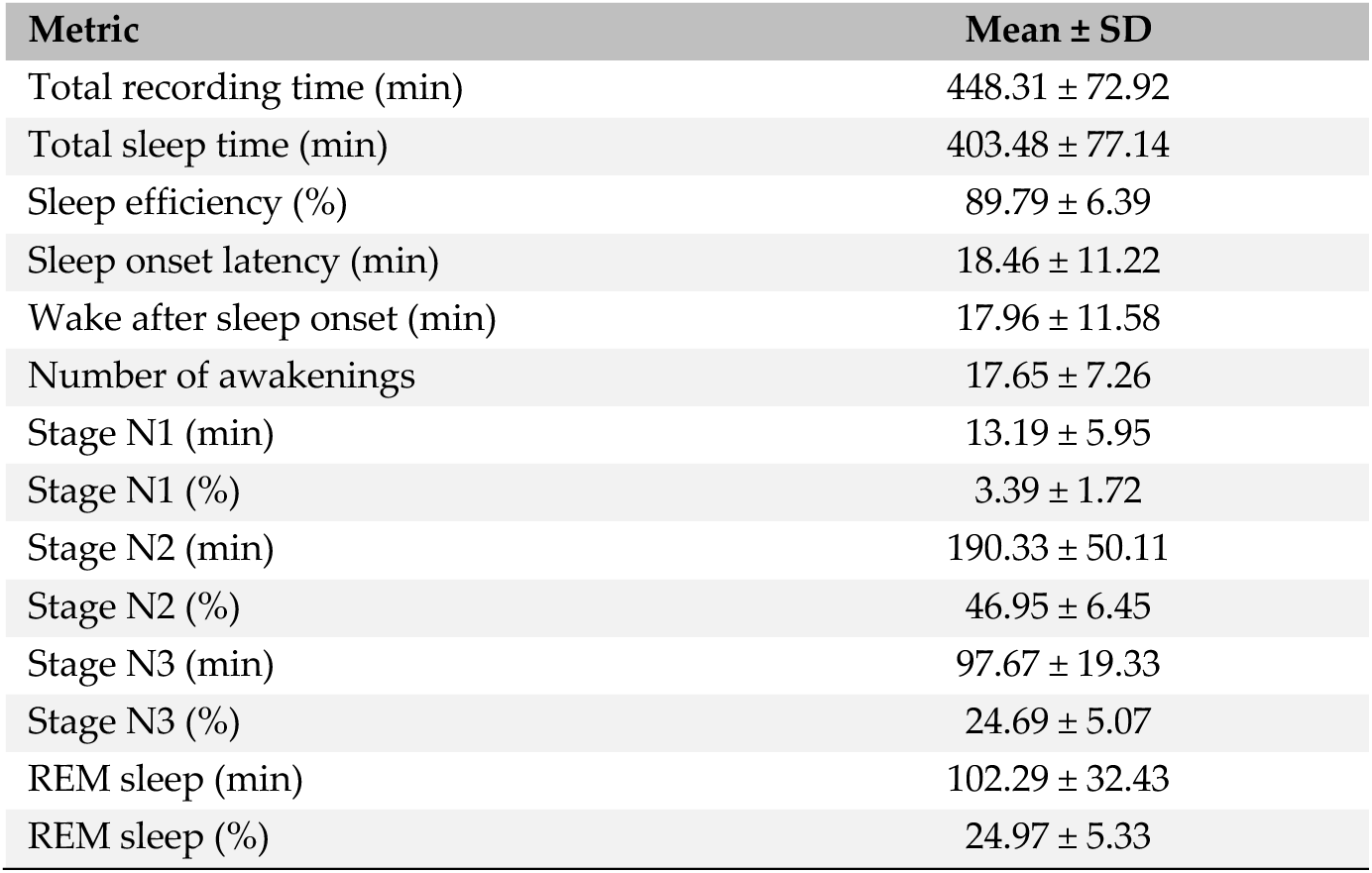
Sleep macrostructure of the stimulation nights.

Fig. 1a illustrates a representative hypnogram and the timing of stimulation across the night of one participant. Across participants, stimuli were predominantly delivered during N3 sleep (81.64 ± 10.57%), followed by N2 (15.98 ± 9.37%), with negligible proportions occurring during wakefulness (1.16 ± 1.07%), REM sleep (1.13 ± 1.27%), and N1 (0.06 ± 0.13%; Fig. 1b).

**Figure 1.**
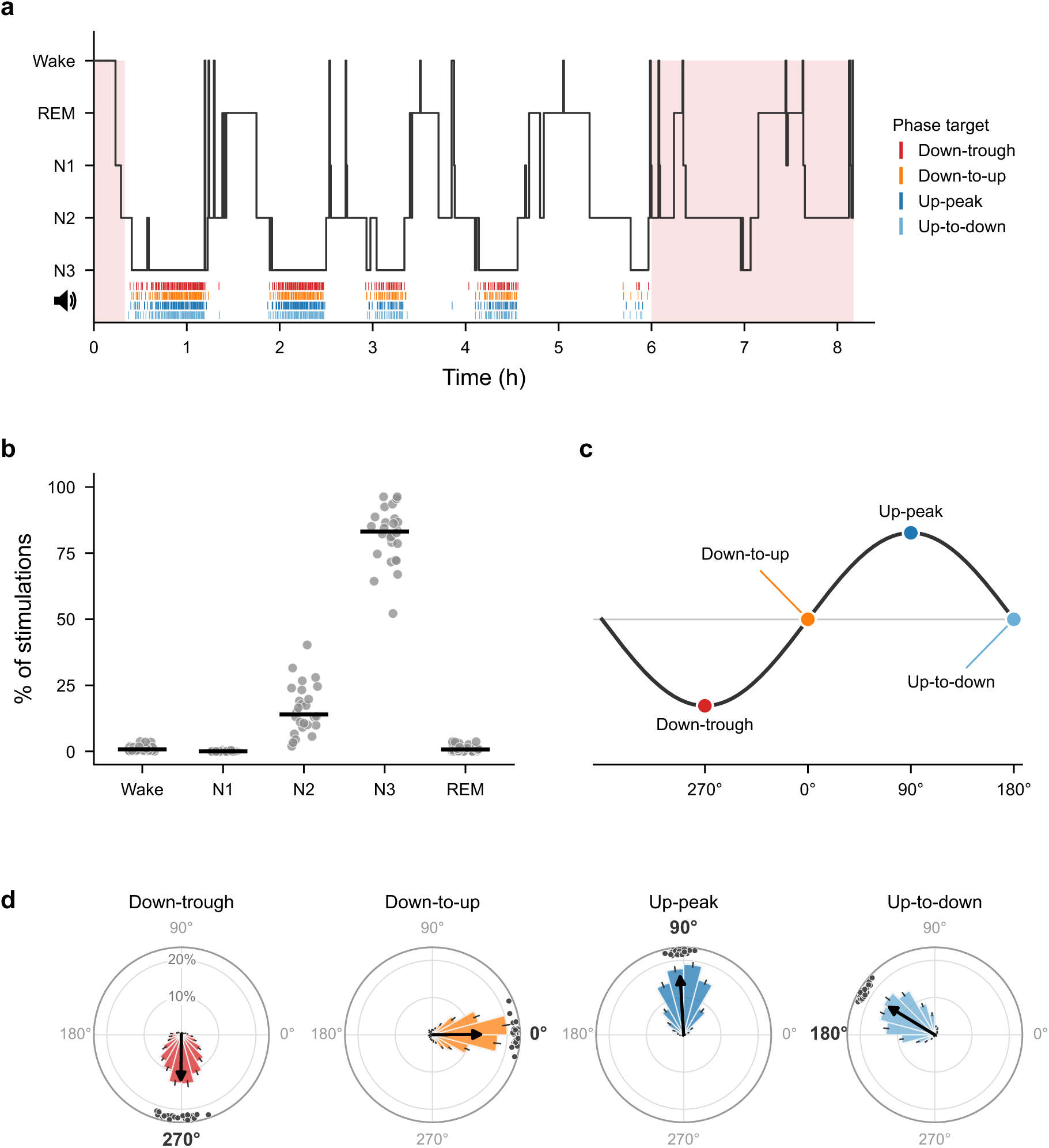
Stimulus delivery across sleep stages and slow-oscillation phase targeting. **(a)** Representative consensus hypnogram with stimulus times shown below in four rows corresponding to the phase targets. Shaded intervals indicate periods when stimulation was disabled: the first 20 min after recording onset and the period after 6 h. **(b)** Participant-level percentages of stimuli delivered during each sleep stage; horizontal bars indicate medians. **(c)** Schematic representation of a slow oscillation showing the four nominal phase targets. **(d)** Phase distributions at the selected N3 stimulation events, shown in 15° bins. Bar heights represent the mean within-participant percentage of events, with SEM error bars. Gray dots around each plot indicate participants’ circular mean phases. Black arrows indicate the circular mean of the participants’ mean directions; arrow length represents the mean within-participant resultant length (R), with R = 1 corresponding to the 20% radial gridline.

Phase targeting showed excellent alignment with the nominal Down-trough, Down-to-up, and Up-peak phases, whereas the Up-to-down target showed a systematic advance of 31.33° and 26.01° in the stimulation and sham conditions, respectively (Table 2; Fig. 1c–d). Mean phase directions were also closely aligned across participants, indicating consistent targeting locations across individuals. The reproducible advance at Up-to-down may reflect a systematic bias associated with the sinusoidal prediction model (see “Predictive targeting across the slow-oscillation cycle” section in “Discussion” section).

**Table 2.**
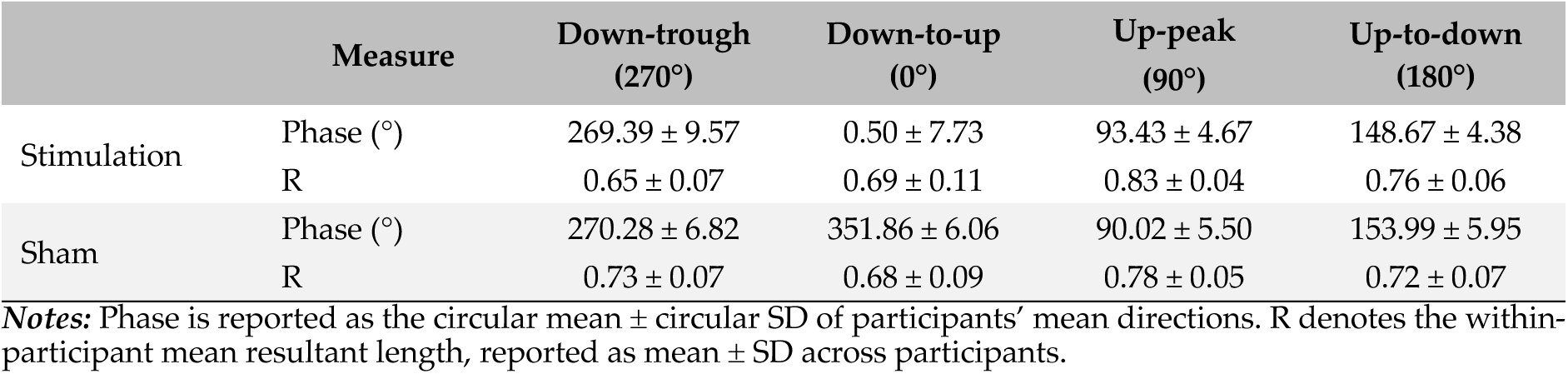
Slow-oscillation phase and concentration at stimulation and sham markers.

Mean resultant lengths indicated that event phases were strongly concentrated around their respective within-participant mean directions, with targeting precision highest at Up-peak in both conditions. Precision was relatively consistent across participants, as reflected by the small standard deviations of individual R values.

### Phase-dependent modulation of the ERP response

Compared with sham, acoustic stimulation elicited a pronounced biphasic cortical response at all four phase targets (Fig. 2a). The stimulation-minus-sham waveforms highlighted this response against the ongoing SO activity, revealing a negative component followed by a positive component, with mean peak latencies across targets ranging from 452 to 519 ms and from 902 to 963 ms, respectively (Fig. 2b).

**Figure 2.**
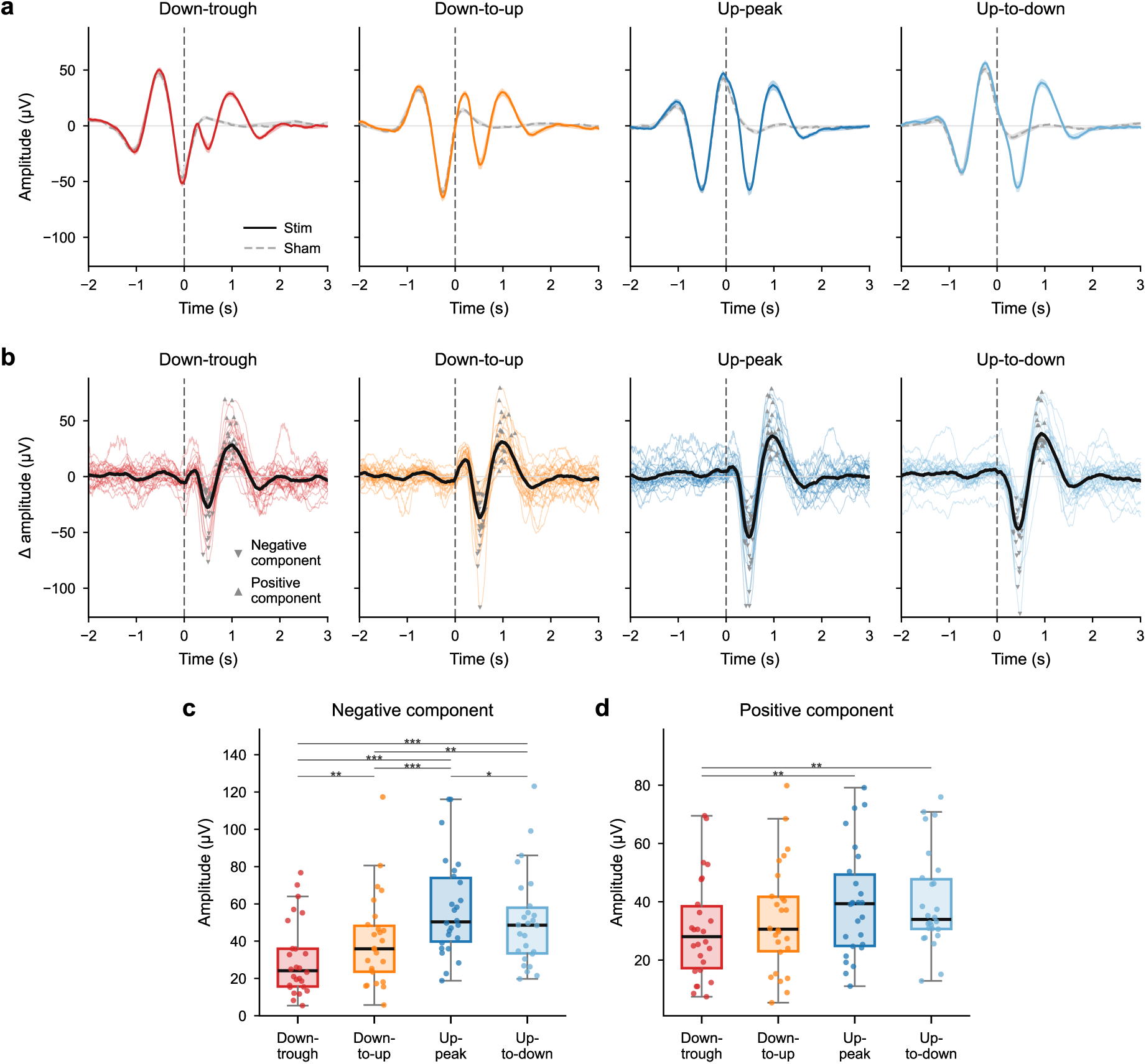
Phase-dependent modulation of ERP amplitude. **(a)** Grand-average ERPs at Fpz–M1 for stimulation (colored solid lines) and sham (gray dashed lines), with shading indicating ± SEM across participants. **(b)** Stimulation-minus-sham difference waveforms for each participant (thin colored lines) and their group average (black line). Gray downward and upward triangles indicate the individually identified negative and positive peaks, respectively. Dashed vertical lines in (a) and (b) mark event onset. **(c, d)** Absolute peak amplitudes of the negative and positive components, respectively. Each point represents one participant; boxes indicate the median and interquartile range (IQR), with whiskers extending to the most extreme values within 1.5 × IQR. Horizontal bars indicate significant pairwise contrasts, with Holm correction applied within each component: \**p* < 0.05, \*\**p* < 0.01, \*\*\**p* < 0.001.

Phase target significantly modulated both components (Fig. 2c–d). For the negative component, the effect was pronounced (*χ²*(3) = 63.32, *p* < 0.001), and all six pairwise comparisons were significant (all *p* ≤ 0.03). Peak amplitude was largest at Up-peak (57.78 ± 26.40 µV), followed by Up-to-down (50.90 ± 25.23 µV), Down-to-up (40.19 ± 24.52 µV), and Down-trough (30.33 ± 20.00 µV).

The positive component also showed an effect of phase target (*χ²*(3) = 19.15, *p* < 0.001), although only two pairwise contrasts survived correction. Amplitude was greater at Up-peak (39.51 ± 18.86 µV) and Up-to-down (39.97 ± 16.75 µV) than at Down-trough (30.59 ± 17.38 µV; both *p* < 0.002). Up-peak and Up-to-down did not differ significantly (*p* = 0.85), and Down-to-up (34.32 ± 18.58 µV) did not differ significantly from any other target (all *p* ≥ 0.09).

### Phase-dependent modulation of slow-wave occurrence

Compared with sham, stimulation was followed by an early increase in slow-wave occurrence, peaking approximately 0.5 s after the marker, and a later increase within W3 (Fig. 3a–b). Phase-target effects were examined on the stimulation-minus-sham differences within the three analysis windows (Fig. 3c).

**Figure 3.**
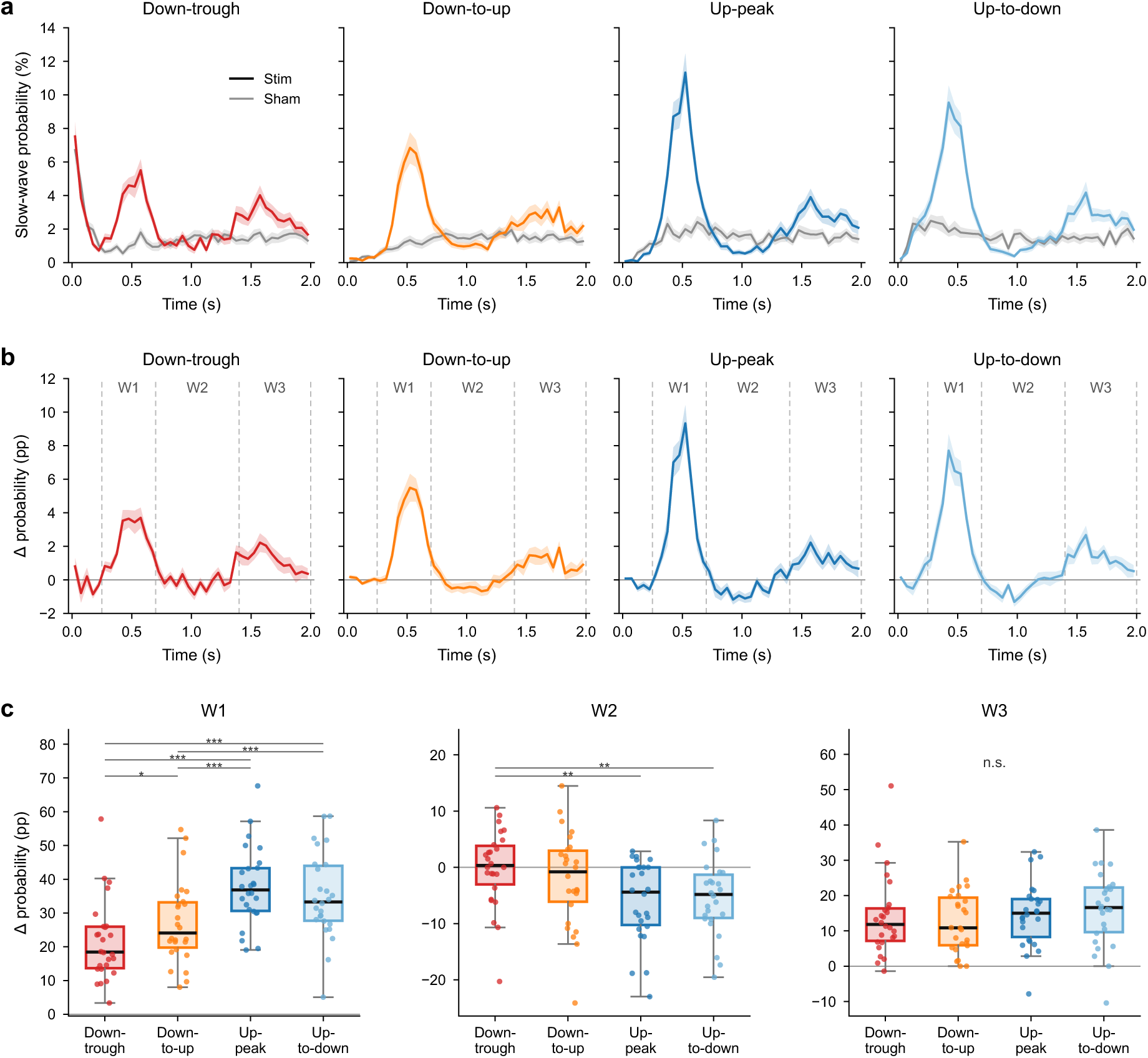
Slow-wave occurrence following stimulation and its dependence on slow-oscillation phase. **(a)** Probability of detecting a slow-wave negative peak in consecutive 50-ms bins after the marker, separately for stimulation (colored lines) and sham (gray lines). **(b)** Within-participant stimulation-minus-sham differences in occurrence probability, expressed in percentage points (pp). Lines and shading in (a) and (b) represent the mean ± SEM across participants. Dashed vertical lines delimit W1 (0.25–0.70 s), W2 (0.70–1.40 s), and W3 (1.40–2.00 s). **(c)** Differential probability of detecting a slow wave within each window. Points represent individual participants; boxes indicate the median and interquartile range (IQR), with whiskers extending to the most extreme values within 1.5 × IQR. Horizontal bars indicate pairwise target comparisons significant after Holm correction within each window: \**p* < 0.05, \*\**p* < 0.01, and \*\*\**p* < 0.001; *n.s.* indicates a nonsignificant omnibus effect of phase target.

In W1, occurrence probability differed markedly between targets (*χ²*(3) = 60.54, *p* < 0.001). The increase was largest at Up-peak (37.77 ± 11.51 pp) and Up-to-down (34.97 ± 12.74 pp), followed by Down-to-up (27.04 ± 12.13 pp) and Down-trough (21.60 ± 11.92 pp). Five of the six pairwise comparisons were significant: Up-peak and Up-to-down each exceeded Down-to-up and Down-trough (all *p* < 0.001), and Down-to-up exceeded Down-trough (*p* = 0.01). Up-peak and Up-to-down did not differ significantly (*p* = 0.15).

In W2, mean differential probabilities were negative, with a significant effect of phase target (*χ²*(3) = 17.38, *p* < 0.001). Values were more negative at Up-peak (−5.98 ± 7.18 pp) and Up-to-down (−5.27 ± 6.75 pp) than at Down-trough (−0.15 ± 6.83 pp; *p* = 0.002 and *p* = 0.007, respectively). No other pairwise comparison survived correction (all *p* ≥ 0.06).

In W3, mean differential probabilities were positive at all targets, ranging from 12.67 pp to 16.16 pp, with no significant effect of phase target (*χ²*(3) = 4.17, *p* = 0.24).

### Slow-wave recurrence and composition of the late response

Late-wave occurrence in W3 includes both waves preceded by an early response and waves occurring without one. We therefore distinguished second waves from late waves alone and examined the probability of recurrence conditional on a first wave in W1.

Among events containing a first wave, recurrence probability ranged from 39.13% to 40.82% across stimulation targets and from 24.28% to 29.15% across sham targets (Fig. 4a). No significant phase-target effect was detected in stimulation (*χ²*(3) = 0.76, *p* = 0.86), sham (*χ²*(3) = 1.60, *p* = 0.66), or their within-participant difference (*χ²*(3) = 1.50, *p* = 0.68; Fig. 4b). Averaged across phase targets, recurrence probability was higher following stimulation than sham, with an estimated within-participant difference of 13.18 pp (*χ²*(1) = 28.69, p < 0.001).

**Figure 4.**
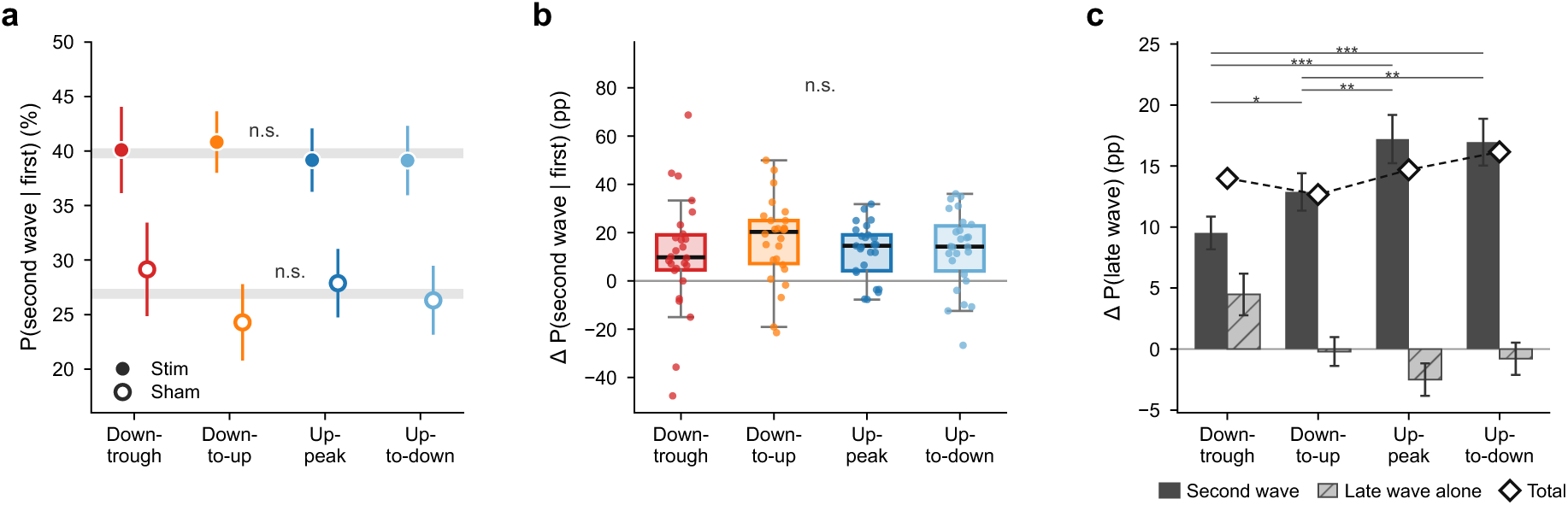
Slow-wave recurrence and late response composition. **(a)** Probability of a second wave in W3 conditional on a first wave in W1, separately for stimulation (filled circles) and sham (open circles). Symbols and error bars represent the mean ± SEM; horizontal gray bands indicate the means across the four targets in each condition. **(b)** Within-participant stimulation-minus-sham differences in recurrence probability, expressed in percentage points (pp). Points represent participants; boxes indicate the median and interquartile range (IQR), with whiskers extending to the most extreme values within 1.5 × IQR. In (a) and (b), recurrence estimates included 26 participants, except for Up-peak in sham and the corresponding stimulation-minus-sham difference (n = 25), because one subject had no first waves in that sham cell; *n.s.* indicates a nonsignificant omnibus effect of phase target. **(c)** Stimulation-minus-sham differences in second-wave occurrence (dark gray bars) and late-wave-alone occurrence (hatched light gray bars). Both are expressed relative to all events, and their sum is the total late-wave occurrence difference (open diamonds). Bars and error bars represent the mean ± SEM. Horizontal bars indicate pairwise target comparisons for second-wave occurrence surviving Holm correction: \**p* < 0.05, \*\**p* < 0.01, and \*\*\**p* < 0.001.

When expressed relative to all events, second-wave occurrence differed across phase targets (*χ²*(3) = 41.01, *p* < 0.001; Fig. 4c). Mean stimulation-minus-sham increases were 9.52, 12.87, 17.20, and 16.95 pp at Down-trough, Down-to-up, Up-peak, and Up-to-down, respectively. Five of the six pairwise comparisons survived Holm correction (all *p* < 0.02); only Up-peak versus Up-to-down was not significant (*p* = 0.84). Thus, targets with higher early-wave response probability also showed greater overall occurrence of first–second wave pairs, despite no detectable target effect on conditional recurrence.

Late-wave-alone occurrence showed the opposite ordering, with mean stimulation-minus-sham differences of 4.47, −0.21, −2.51, and −0.80 pp, respectively (*χ²*(3) = 20.35, *p* < 0.001). Because this measure uses all events as its denominator, it also reflects the proportion of events without a first wave: targets with greater early-wave occurrence leave fewer events available to contribute to the late-wave-alone category. Its variation therefore does not, by itself, indicate a separate phase dependence of late-wave generation. The opposing contributions of second waves and late waves alone offset one another in the total W3 probability, which showed no significant phase-target effect.

### Slow-wave morphology across phase targets

Slow waves detected in W1 following stimulation had more negative troughs (−23.04 µV, *χ²*(1) = 35.03, *p* < 0.001), higher positive peaks (+23.48 µV, *χ²*(1) = 38.93, *p* < 0.001), and steeper slopes (+124.84 µV/s, *χ²*(1) = 47.04, *p* < 0.001) than those detected following sham. Wave duration did not differ significantly between conditions (+6.03 ms, *χ²*(1) = 0.26, *p* = 0.61). These stimulation-related differences showed no significant dependence on phase target (Fig. 5). The condition × target interaction was not significant for negative-peak voltage (*χ²*(3) = 1.92, *p* = 0.59), positive-peak voltage (*χ²*(3) = 0.90, *p* = 0.83), duration (*χ²*(3) = 5.63, *p* = 0.13), or slope (*χ²*(3) = 0.35, *p* = 0.95).

**Figure 5.**
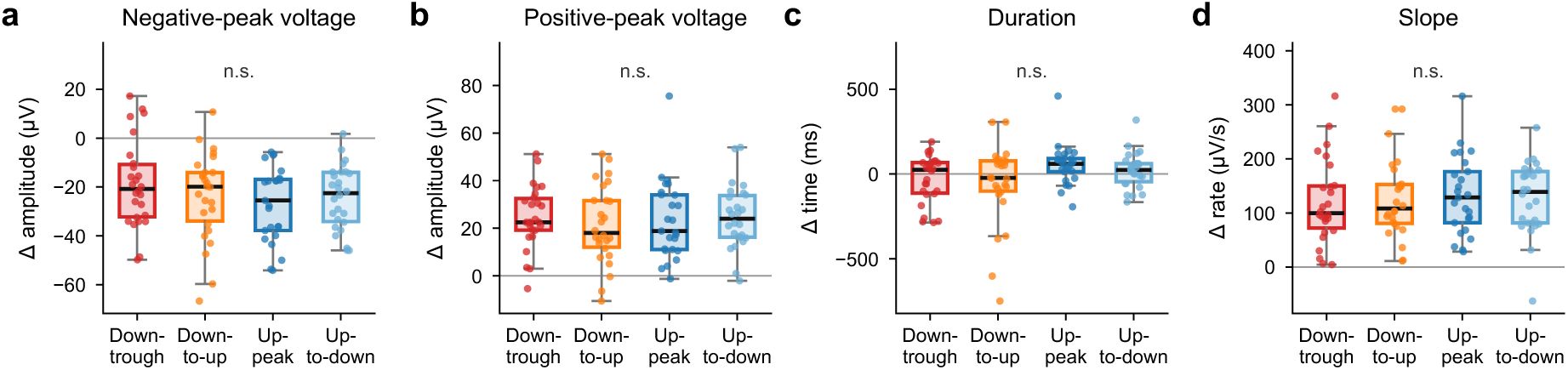
Stimulation-related differences in slow-wave morphology across phase targets. Within-participant stimulation-minus-sham differences in the morphology of slow waves detected in W1 (0.25–0.70 s): **(a)** negative-peak voltage, **(b)** positive-peak voltage, **(c)** wave duration, and **(d)** slope. Points represent differences between participant-level condition means; boxes indicate the median and interquartile range (IQR), with whiskers extending to the most extreme values within 1.5 × IQR. Differences included 26 participants at each target, except Up-peak (n = 25), because one participant had no slow waves in that sham cell. Horizontal gray lines indicate zero difference. The label *n.s.* indicates a nonsignificant condition × phase-target interaction in the individual-wave mixed-effects model.

### Slow-oscillation phase and response probability

The probability of detecting an early slow wave varied markedly with the phase of the SO cycle in both stimulation and sham conditions (Fig. 6a). To account for the phase-dependent occurrence of spontaneous slow waves, the stimulation-related increase in response probability was estimated from the within-participant difference between the fitted stimulation and sham curves. This increase was evident throughout the cycle and strongly modulated by phase, indicating that the timing of sound delivery within the ongoing oscillation was closely associated with the likelihood of eliciting an early cortical slow-wave response (Fig. 6b). Moreover, the fitted curves closely followed the empirical probabilities calculated in 20° phase bins, faithfully capturing the pronounced phase-dependent pattern already apparent in the observed data. The estimated increase in response probability was greatest at 119° (95% CI, 106–129°), reaching 43.23 pp (95% CI, 38.08–48.39), and smallest at 261° (95% CI, 250–274°), reaching 9.77 pp (95% CI, 5.97–13.56). The maximum estimated increase was therefore approximately 4.4 times the minimum. The maximum and minimum extrema occurred 29° after the nominal Up-peak and 9° before the nominal Down-trough, respectively.

**Figure 6.**
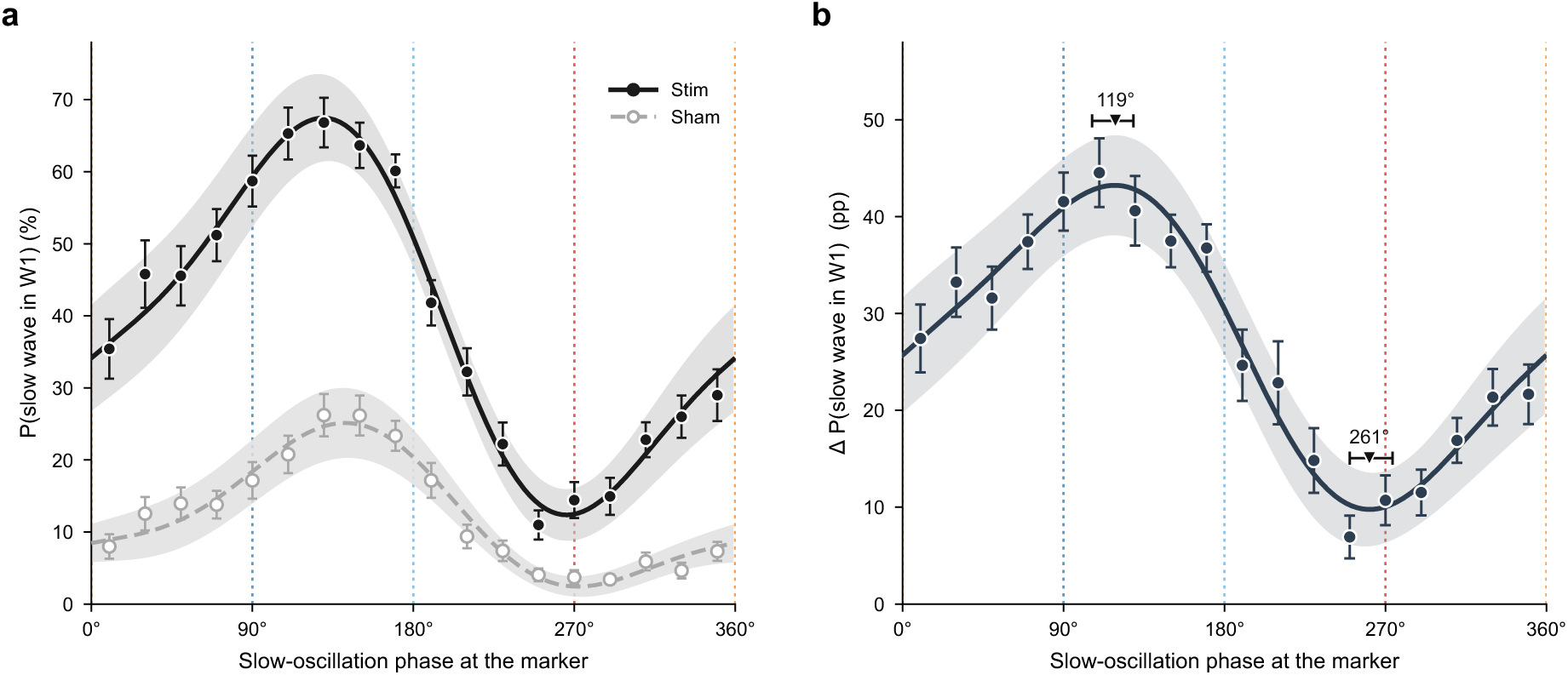
Slow-oscillation phase as a continuous predictor of slow wave occurrence. **(a)** Probability of detecting a slow wave in W1 (0.25–0.70 s) as a function of estimated phase at the marker, separately for stimulation (black, filled circles) and sham (gray, open circles). Points and error bars represent participant-level probabilities in 20° phase bins, summarized as mean ± SEM. Lines represent models containing the first two harmonics, fitted separately for each participant and condition and subsequently averaged across participants. Shading indicates pointwise 95% confidence intervals. **(b)** Within-participant stimulation-minus-sham differences, expressed in percentage points (pp), with the same conventions for points, lines, and shading. The maximum and minimum of the group-average difference curve are marked with triangles, while horizontal whiskers indicate their 95% confidence intervals. Colored vertical dotted lines indicate the nominal phase targets.

### Phase-dependent modulation of spindle-band power

The time-frequency maps showed an early increase in delta-theta power following stimulation, consistent with the slow-wave-like response observed in the ERP analysis, followed by a distinct spindle-band response centered near 14 Hz and 1 s after the marker (Fig. 7a–b). Differential sigma power increased at all four targets, with a similar temporal profile but different magnitudes (Fig. 7c).

**Figure 7.**
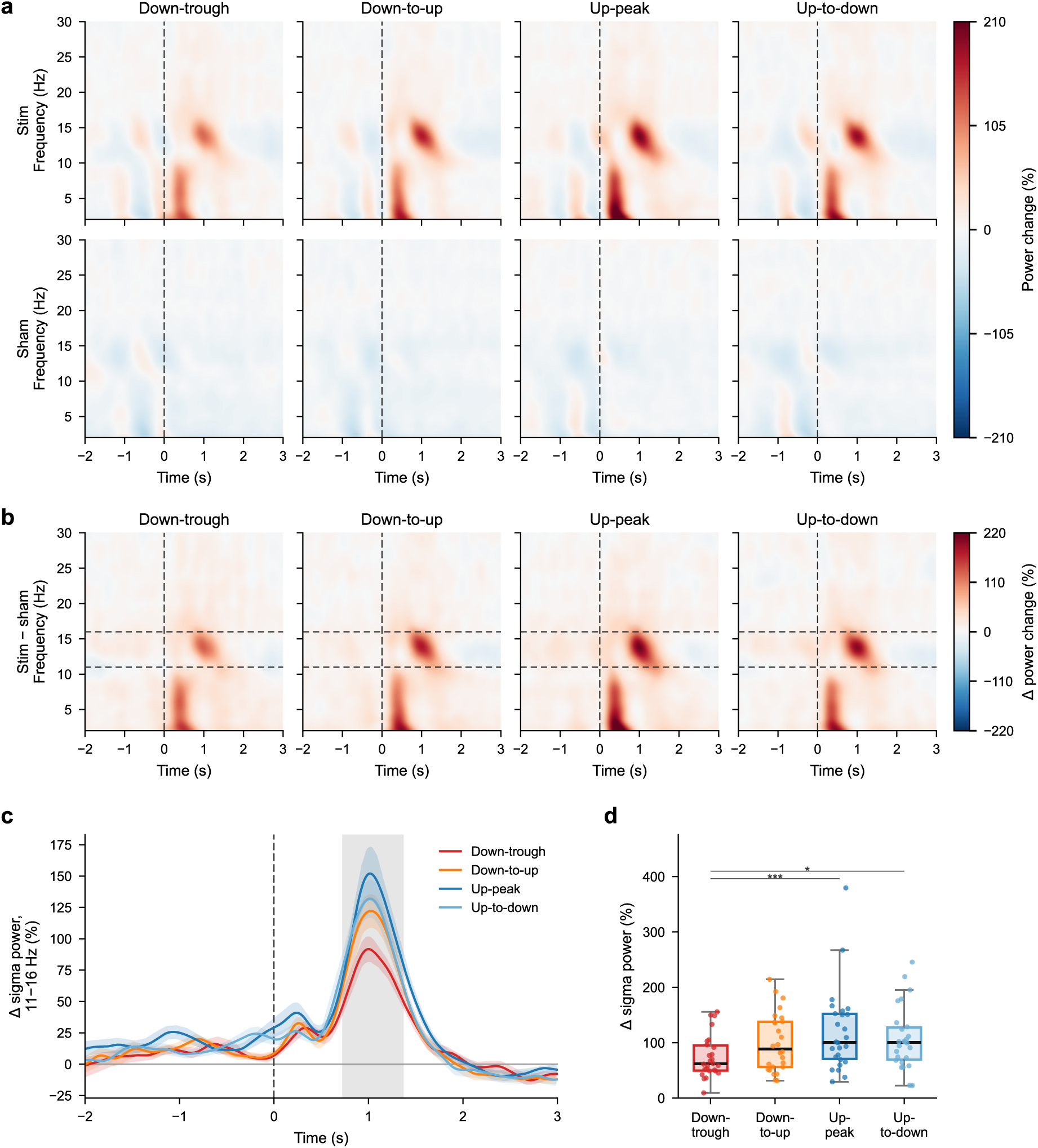
Time-frequency responses and phase-dependent modulation of spindle-band power. **(a)** Grand-average time-frequency maps for stimulation (top row) and sham (bottom row), expressed as percentage change from the −3 to −2.5-s baseline. **(b)** Within-participant stimulation-minus-sham maps, averaged across participants. Horizontal dashed lines delimit the sigma band (11–16 Hz); vertical dashed lines mark event onset. **(c)** Differential sigma-power time courses, shown as mean ± SEM. The gray band indicates the analysis window (723–1,373 ms), defined by the full width at half maximum of the target-averaged response. **(d)** Differential sigma power averaged over this window. Points represent participants; boxes indicate the median and interquartile range (IQR), with whiskers extending to the most extreme values within 1.5 × IQR. Horizontal bars indicate significant Holm-corrected pairwise comparisons: \**p* < 0.05 and \*\*\**p* < 0.001.

Sigma power averaged over the 723–1,373-ms window differed significantly across phase targets (*χ²*(3) = 16.16, *p* = 0.001; Fig. 7d). Mean stimulation-minus-sham changes were 74.55 ± 38.33% at Down-trough, 100.18 ± 52.80% at Down-to-up, 119.99 ± 75.32% at Up-peak, and 107.32 ± 56.43% at Up-to-down. Up-peak and Up-to-down significantly exceeded Down-trough (*p* < 0.001 and *p* = 0.02, respectively). No other pairwise comparison survived correction (all *p* ≥ 0.10).

### Slow-wave response probability as a mediator of sigma enhancement

The mediation analysis examined whether early-wave response probability accounted for the association between phase target and sigma enhancement (Fig. 8a). Phase target significantly influenced early-wave response probability (path *a*: *χ²*(3) = 60.54, *p* < 0.001), which was positively associated with sigma power within participants after adjustment for target (path *b*: 1.34% per pp, 95% bootstrap *CI* [0.39, 2.30], *p* < 0.01; Fig. 8b). The total effect of phase target on sigma power was significant (path *c*: *χ²*(3) = 16.16, *p* = 0.001), whereas the direct effect was no longer statistically significant after inclusion of response probability (path *c′*: *χ²*(3) = 3.35, *p* = 0.34). Including response probability reduced the estimated between-target dispersion in sigma power by 71.67% (95% bootstrap *CI* [25.02, 89.84], *p* = 0.01). Indirect effects (*a* × *b*) were significant for all three targets relative to Down-trough (*p* = 0.029 for each contrast). Overall, these results supported a crucial role for early-wave response probability as a mediator of the association between phase target and sigma enhancement.

**Figure 8.**
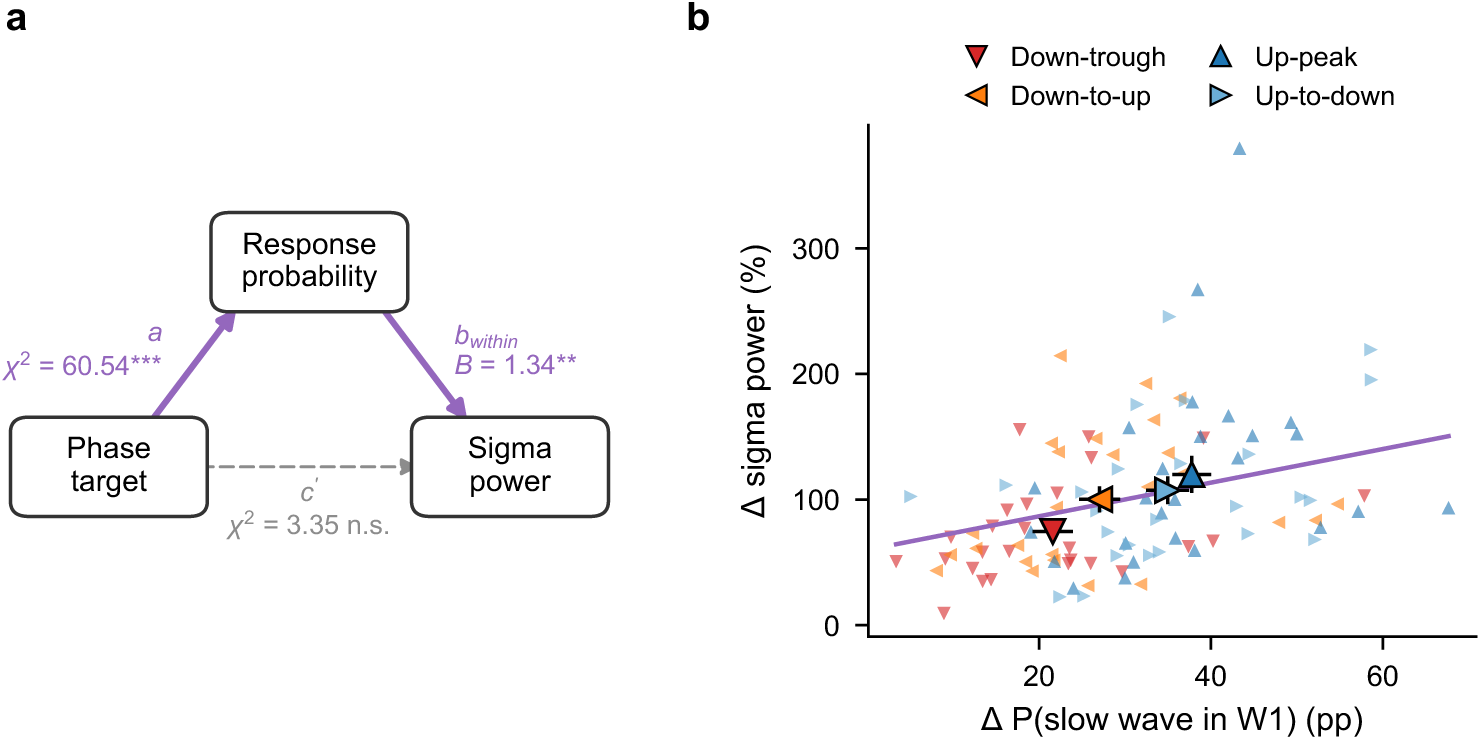
Mediation of the association between phase target and sigma power by early-wave response probability. **(a)** Mediation model with phase target as predictor, differential W1 response probability as mediator, and differential sigma power as outcome. Paths *a* and *c′* are summarized by likelihood-ratio *χ²* statistics. Path *b* represents the unstandardized within-participant mediator coefficient, adjusted for target and the between-participant component of response probability. Solid arrows indicate significant associations; the dashed arrow indicates the nonsignificant direct effect. **(b)** Differential response probability and sigma power for each participant and target. Small symbols represent participant-level observations; large symbols show target means with SEM in both directions. The line illustrates the within-participant mediator slope, whereas points show the unadjusted observations. Response-probability differences are expressed in percentage points (pp). \*\**p* < 0.01; \*\*\**p* < 0.001; *n.s.*, not significant.

## Discussion

This study characterized how the phase of the ongoing SO shapes the cortical response to single sounds during N3 sleep, using a predictive algorithm that targeted four points of the cycle on a self-applied wearable device at home. The system delivered more than eight in ten stimuli during N3 without an online stage classifier and reached three of the four cardinal targets with high accuracy and precision across and within participants, while the up-to-down zero crossing was systematically anticipated. Physiologically, stimulation elicited a pronounced N550–P900 sequence that defines the auditory-evoked K-complex, but the size of this response followed a clear phase gradient, from the up-peak to the down-trough. Event-level analyses showed where the gradient lies: phase determined how often a sound evoked a slow wave, whereas the evoked cortical response, larger and steeper than those occurring spontaneously at matched events, had the same morphology at every target. Once an early wave occurred, a second wave followed in approximately 40% of cases, with remarkably similar recurrence across phase targets. Continuous-phase modeling located the greatest increase in early-wave probability shortly after the positive SO peak. Finally, we provided evidence that stimulation phase modulated the magnitude of spindle-band power enhancement, following a gradient consistent with slow-wave recruitment; this phase dependence was largely accounted for by the probability of evoking an early slow-wave response.

### Predictive targeting across the slow-oscillation cycle

The targeting results demonstrate the practical flexibility of sinusoidal prediction while distinguishing accuracy, precision, and consistency across individuals. The mean delivered phases at the Down-trough, Down-to-up, and Up-peak targets closely matched their nominal values. Mean phase directions were tightly clustered across participants, and event phases were strongly concentrated around the corresponding within-participant means, supporting reproducible targeting performance across users and recordings. These complementary measures establish that the physiological comparisons were supported by consistent manipulation of stimulation timing. The Up-to-down target was the exception in accuracy, showing a systematic advance of approximately 31° during stimulation and 26° at sham markers. The comparable displacement in the absence of sound indicates that the advance cannot be attributed to the influence of the evoked response on offline phase estimation. Instead, it highlights a potential intrinsic limitation of a predictive approach that assumes the recent waveform will continue as a periodic sinusoid. Slow waves have been conceptualized as the EEG expression of cortical bistability, in which a synchronized down-state of neuronal silence is followed by an up-state of neuronal firing [35, 36]. This sequence suggests a directional organization of individual slow-wave events, which a sinusoidal model may capture along their negative-to-positive trajectory. Prediction may become less reliable beyond the positive peak, when the waveform can gradually return toward baseline rather than develop into another negative deflection. By extrapolating a continuing oscillation, the model would then predict the descending zero crossing too early, providing a plausible explanation for the phase advance observed here. We therefore interpret this target-specific bias as indirect support for the possibility that, in spontaneous N3 activity, the progression from a negative to a positive half-wave is more consistently preserved than the subsequent return to a negative half-wave. The practical consequence is that the nominal Up-to-down condition sampled the descending positive flank rather than the intended 180° crossing.

### Phase-dependent recruitment of a morphologically conserved response

The stimulation-minus-sham ERP showed the characteristic negative–positive sequence of an auditory-evoked K-complex at all four phase targets [8,17]. The negative and positive components peaked at 0.45–0.52 s and 0.90–0.96 s, respectively, consistent with the approximate latencies conventionally associated with the N550–P900 complex, with the slightly earlier negative component potentially reflecting the young age of the sample [37]. The amplitude of both components varied with phase target, most prominently for the negative one, which decreased progressively from Up-peak to Up-to-down, Down-to-up, and Down-trough. Considered in isolation, the observed gradient could suggest that stimulation at favorable phases elicits intrinsically larger cortical responses, although the event-level findings support a different interpretation.

Indeed, the stimulation-related increase in the probability of detecting a discrete early slow-wave response was greatest at Up-peak, followed by Up-to-down, Down-to-up, and Down-trough. The increase at Up-peak was approximately 75% greater than at Down-trough, supporting a robust phase effect at the level of response recruitment. Furthermore, wave-level analyses showed that events detected after stimulation generally had more negative troughs, higher positive peaks, and steeper slopes than those detected after sham, while none of these stimulation-related morphological differences showed a significant interaction with phase target. Together, these findings support two main conclusions. First, sound did not simply recruit additional waves resembling those occurring spontaneously; it elicited events with morphological characteristics consistent with K-complexes, the prototypical reactive slow waves [16], and with the slow-wave subtype recently linked to early thalamic involvement [38]. Second, phase strongly influenced how often a response was recruited, whereas the morphological change associated with individual sounds was broadly conserved across targets. This pattern closely aligns with previous evidence supporting the all-or-none nature of K-complexes, whereby changes in sound intensity altered the probability of eliciting a K-complex without corresponding changes in its principal morphological components [17]. Our findings suggest that the phase of the ongoing SO can represent another factor modulating the probabilistic threshold for recruiting such a reactive slow wave.

Results further agree with the two lines of evidence that pointed to the up-state as the most effective SO phase. Navarrete et al. [7] found the largest responses for clicks near the positive peak, and in a large adolescent cohort, tones delivered at random intervals during the positive half of the SO cycle were more often followed by a slow wave than tones delivered during the negative half [11], with a maximum near the positive peak in a continuous analysis [12].

However, the present findings contrast sharply with those from closely related protocols assessing comparable physiological outcomes. In a within-subject reanalysis of 12 participants stimulated at the up- and down-phase on separate nights, Leach et al. [8] found no significant phase differences in the early response, whether measured as the evoked potential, slow-wave activity, or sigma power. A subsequent analysis of K-complex occurrence following isolated sounds, comparing 10 participants receiving up-phase stimulation with 14 different participants receiving down-phase stimulation, likewise found no significant phase difference in the stimulation-related increase [9]. In our data, the same measures differed markedly: the up-peak almost doubled the probability of evoking an early slow wave relative to the down-trough, the negative ERP component was almost twice as large, and sigma power was 1.61 times higher. The discrepancy therefore extends across response occurrence, averaged cortical potentials, and spindle-band enhancement. Their nominal targets, 35° and 245° [39], lay on the ascending positive and descending negative flanks, respectively, rather than at the peak and trough. However, target selection alone does not readily explain the absence of phase differences: even our Down-to-up versus Down-trough comparison, involving the nominal targets closest to theirs, showed significant differences in both early-wave probability and negative ERP amplitude. Other differences include smaller samples, spatially averaged rather than frontal outcome measures, and comparisons across separate nights rather than interleaved targets within the same night [8]; the subsequent phase comparison additionally relied on separate participant samples [9]. Although these factors may contribute to the discrepancy, they do not provide a compelling explanation for the absence of the pronounced phase differences observed here across multiple outcomes. Differences in the implementation of stimulation (i.e., acquisition hardware, phase-tracking algorithms, and the timing and delivery of auditory stimuli) therefore warrant closer examination as potential sources of disagreement between protocols.

More broadly, the null findings of Leach et al. [8, 9] form the empirical basis of the dual-process model [10], which proposes that sufficiently separated sounds evoke a stereotyped, globally synchronized K-complex independently of phase, whereas phase-specific local effects emerge during rapid stimulation trains. Our data allow a direct test of the first component of the model and do not support it, showing that a response can retain a broadly conserved morphology while its recruitment remains strongly phase dependent. Stereotyped expression and phase-sensitive elicitation are therefore compatible, and should not be treated as competing descriptions.

Why should the probability of a reactive, K-complex-like response depend so strongly on phase? The waves evoked here resemble the slow-wave subtype characterized by early thalamic involvement, large and synchronized waves that are more often classified as K-complexes and more often associated with spindles, including in N3 [38]. Such waves are thought to arise when diffusely projecting ascending inputs synchronize cortical off-periods [38]. In this view, a sound engages the ascending pathways in the same way at every phase, and the cortical state at its arrival determines whether this input is converted into a synchronized down-state. Near the end of the positive half-wave, the depolarized cortex is poised for the transition to the down-state, and an incoming volley is most likely to trigger it; at the trough the cortex is already hyperpolarized, and the same input is less often converted into a new wave.

This interpretation also bears on the use of down-phase stimulation as a means to suppress slow waves. Sounds timed to the down-phase have been used to perturb slow-wave activity locally [40], reduced delta power over days of stimulation in rats [41], and within stimulus trains have been associated with local reductions of slow-wave activity [9]. The evidence in humans is, however, inconsistent: in 23 participants, down-phase stimulation did not decrease slow-wave activity relative to sham and even increased it at a global level [42]. For isolated sounds, our data offer no support for a suppressive effect. A sound delivered at the down-trough still evoked more early slow waves than a silent event at the same phase, was accompanied by a robust sigma increase, and produced evoked waves of the same morphology as at any other target. The ongoing phase lowered the probability of a response but did not turn the response into something else.

### Phase-independent recurrence after the initial evoked response

The temporal distribution of detected waves further distinguished the initial response from subsequent activity. The early increase was followed by reduced slow-wave occurrence during W2, particularly at the phase targets producing the strongest early recruitment, consistent with a transient refractory period following K-complex-like responses [43, 44].

A renewed increase appeared in W3. Importantly, the probability of a wave in this later window is not equivalent to the probability that an initial response continues. W3 contains both late waves preceded by an early wave and late waves occurring without one. Examining recurrence conditional on an early wave revealed a clear result: approximately four in ten early responses were followed by a second wave, with virtually the same estimated recurrence across stimulation targets. Recurrence was also higher following stimulation than sham, by approximately 13 pp. However, the appreciable recurrence in sham indicates that N3 already provides a cortical context favorable to repeated slow-wave synchronization, which stimulation appears to engage more strongly. Within this context, the K-complex-like nature of the initial response does not preclude the emergence of a subsequent oscillatory cycle. Together, these findings suggest that phase primarily regulates the initiation of the sequence rather than its continuation, with favorable targets producing more first–second wave pairs through greater recruitment of the initial response.

The decomposition also explains why total W3 occurrence showed no target effect. Targets with greater early recruitment contributed more late waves belonging to first–second pairs, while the late-wave-alone component showed the opposite ordering. These contributions offset one another when summed. Because the latter component uses all events as its denominator, its size also depends on how many events remain without an early wave; it should not be interpreted as evidence for a separate, oppositely directed phase effect on isolated late-wave generation.

### A continuous map of cortical response probability

The four targets, together with the natural dispersion around each of them, covered the SO cycle densely enough to model response probability as a continuous function of phase, further refining the categorical comparisons.

Our analysis placed the largest stimulation-related increase in response probability at 119°, consistent with the comparable effectiveness of the Up-peak and advanced Up-to-down targets, delivered on either side of this optimum. Conversely, the smallest increase occurred at 261°, just before the negative trough. Importantly, the fitted curves closely followed the probabilities observed in phase bins, supporting the interpretation that the phase-dependent profile is a property of the data rather than of the model.

These results refine the favorable up-state interval identified previously [7, 11, 12], offering a practical map of phase-dependent cortical recruitment. For PTAS studies under comparable stimulation conditions (i.e., frontal EEG derivation in young adults), the curve can help guide target selection according to the likelihood of recruitment one aims to achieve.

The map also calls into question the widespread choice of pre-peak targets in a large part of the literature [5, 14, 39, 42, 45]. If the goal is to maximize cortical recruitment, our data indicate that sounds should be delivered shortly after the positive peak rather than before it.

### Sigma enhancement following early-wave recruitment

The time-frequency response showed an early delta–theta increase, consistent with observed ERP profiles, followed by a later sigma enhancement centered near 14 Hz and approximately 1 s after stimulation. Its timing relative to the positive ERP component is consistent with the established association between slow-wave positive phases and spindle activity [1, 3, 8], and replicates the sequence reported in previous studies [3, 5, 8, 10, 14, 15].

Sigma enhancement occurred at every target but was larger at Up-peak and Up-to-down than at Down-trough, broadly following the early-wave recruitment profile. The mediation analysis provided direct statistical support for this relationship. Within participants, greater differential early-wave probability was associated with greater differential sigma power after adjustment for target. Including response probability reduced the estimated between-target dispersion in sigma power by approximately 72%, the indirect effects were significant for all three contrasts against Down-trough, while the remaining omnibus target effect was no longer significant. Thus, the phase dependence of sigma enhancement was largely accounted for by differences in recruiting the preceding cortical response.

A plausible physiological interpretation is that favorable phases increase the probability of engaging a slow-wave response and its associated thalamocortical sequence, thereby increasing the average sigma response. This is compatible with K-complex-related spindle recruitment [10, 16] and with recent evidence linking large, efficiently synchronized slow waves to early thalamic involvement and spindle activity [38]. Those findings support a framework in which cortical state and thalamocortical response generation interact, rather than operating independently.

### Practical and translational implications

All results were obtained in an unsupervised night at home, with a device applied by the participants themselves. This adds to the growing effort to bring auditory stimulation beyond the laboratory [45–47] and shows that a simplified setup can support not only stimulation but also a fine-grained, prospective analysis of its physiological effects. Simplification, however, cannot come at the cost of signal polarity. Phase is a property of the recorded derivation, and targeting a phase requires that the positive and negative half-waves of the recorded signal correspond to cortical up- and down-states. This is guaranteed by a conventional mastoid reference, and this is why we first validated the fronto-mastoid configuration used here against simultaneous polysomnography, showing a close correspondence of slow waves and spindles and reliable automated staging [18]. That validation was obtained in a comparably young sample and supports the accuracy of the staging and slow-wave metrics on which the present analyses rest.

Our results have a practical implication for the design of simplified PTAS algorithms. At 1 Hz, the interval between the positive peak and the estimated optimum is approximately 80 ms. Predictive methods, including ours, are built to anticipate the up-state, yet the most effective window opens just after it. A simpler approach that detects the positive peak and then delivers the sound within the following tens of milliseconds would naturally land in this window, and the latency of online signal processing and sound delivery, usually a constraint to be compensated, would paradoxically work in its favor.

The present findings have also methodological implications for the characterization and reporting of auditory stimulation effects. Alongside widely used ERP measures, discrete estimates of cortical response occurrence, ideally complemented by individual-wave morphology, should become standard readouts of auditory stimulation to provide a more complete account of what is being elicited. We recognize that any attempt to discretize the evoked response necessarily depends on predefined detection criteria, and that the resulting estimates may vary with recording montage, sleep stage, and population. Nevertheless, when these criteria and recording conditions are harmonized, event-based measures can yield quantities that are more directly comparable across studies than ERP waveforms alone. Such standardization could improve comparability in a research field characterized by substantial heterogeneity in both physiological and behavioral outcomes [4, 48, 49].

Identifying the cortical state that maximizes the probability of a response may matter beyond sleep electrophysiology. Recent work showed that auditory stimulation can increase cerebrospinal fluid flow during sleep [50]. In that study stimuli targeted a single phase before the peak, and events were grouped by the phase they actually reached; the increase in fluid flow emerged only for sounds arriving just after the positive peak, the portion of the cycle where our map places the highest response probability. The two studies are otherwise difficult to compare: recordings were obtained during an afternoon nap inside the scanner, mostly in N2, with fewer than one hundred stimulation events per participant, and no event-level measure of cortical response was reported. Intriguingly, although the evoked responses in that study were approximately four- to five-fold smaller than those observed here at comparable phases, even this modest response yielded a phase-specific physiological effect, further underlining the value of targeting the phase that maximizes recruitment. Studies in older adults have similarly associated the magnitude of the individual electrophysiological response to stimulation with memory gains and with changes in plasma amyloid, in the absence of consistent group-level benefits [51, 52]. If the benefit depends on the response, a stimulation strategy that evokes it more often is a natural candidate for improving outcomes.

### Limitations

The sample consisted of healthy young adults, and the phase map should not be assumed to transfer unchanged to older adults or clinical populations, in whom auditory responsiveness and the timing of optimal stimulation may differ [7, 35].

Moreover, our analyses were restricted to N3. This was an operational choice dictated by the performance of the algorithm, which delivered more than eight in ten stimuli in N3 and too few in N2 for a robust analysis, and it provided a homogeneous neurophysiological background free of the confounding effect of pooling stages. Whether the same phase dependence holds in N2 remains to be established. The home setting, which allowed sleep to be studied without the constraints of an unfamiliar laboratory, came at the cost of a single frontal channel. Targeting from a frontal derivation is standard in this field [3, 5, 7, 8, 13, 14, 39, 42, 45–47, 50], but it precluded the analysis of response topography and propagation. Phase at each event was estimated offline with a zero-phase filter, applied identically to stimulation and sham events; this estimator uses the whole cycle surrounding the marker and does not require extrapolation of the oscillation. However, we noted that alternative causal estimators considered during method development, which use only the signal preceding the marker, yielded the overall same picture. Finally, the study examined acute physiological responses without assessing behavioral or clinical outcomes. Whether the phase that maximizes cortical recruitment also optimizes the downstream benefits of PTAS therefore remains unresolved.

## Conclusions

Slow-oscillation phase gates the recruitment of stereotyped cortical responses during human deep sleep. Rather than modulating the morphology of individual evoked slow waves, the ongoing oscillatory state primarily regulates the probability of their occurrence. Once recruited, the cortical response shows a similar susceptibility to initiate a subsequent oscillatory cycle regardless of stimulation phase, potentially reflecting an intrinsic propensity of cortical networks to sustain slow-wave synchronization. Moreover, the probability of recruiting this initial response largely accounts for the phase dependence of spindle-band enhancement, suggesting a mechanistic contribution of the instantaneous state of the cortical circuits to the expression of thalamocortical dynamics. Overall, these findings highlight how endogenous brain oscillations regulate sensory responsiveness and shape subsequent oscillatory dynamics by governing the recruitment of discrete physiological events. This perspective calls for a reconsideration of how the effects of auditory stimulation are interpreted and quantified, with measures of response probability complementing conventional evoked potentials and spectral measures. From an application perspective, PTAS can be reliably implemented at home using wearable EEG technology, and the continuous mapping of cortical responsiveness across the slow-oscillation cycle provides an empirical basis for optimizing stimulation timing, identifying the period shortly after the positive peak as the most effective for response recruitment.

## Acknowledgements

During the preparation of this work, the authors used Claude (Anthropic; Opus 5.5) to assist with developing and refining Python and R code for data processing, statistical analysis, and visualization under their supervision. ChatGPT (OpenAI; GPT6 Astra) was used to assist with manuscript drafting and editing. The authors reviewed and verified all code, outputs, text, and references and take full responsibility for the content of the article.

## Author contributions

**Federico Salfi:** conceptualization, software, data curation, visualization, methodology, investigation, formal analysis, supervision, writing – original draft, writing – review and editing. **Domenico Corigliano:** software, data curation, methodology, investigation, writing – review and editing. **Giulia Amicucci:** investigation, writing – review and editing. **Michele Ferrara:** supervision, writing – review and editing.

## Data availability

The data underlying this article will be shared on reasonable request to the corresponding authors.

