## Supplementary Methods for "Slow-oscillation phase gates the recruitment of stereotyped cortical responses during human deep sleep"

### Supplementary Methods S1.

#### Signal-quality screening for automated sleep staging

Channel eligibility for the staging ensemble was assessed separately for each 30-s epoch using the raw EEG, independently of the staging predictions. Peak-to-peak amplitude was computed as the difference between the 99th and 1st percentiles of the epoch samples. A channel was excluded from an epoch if any of the following criteria were met: (i) peak-to-peak amplitude below 30 µV, indicating possible electrode dropout; (ii) more than 20% of consecutive samples differing by less than 0.1 µV, indicating a flat signal; (iii) more than 2% of samples at the EDF recording limits of ±1975.94 µV, indicating saturation; (iv) peak-to-peak amplitude above 800 µV together with a high-frequency power ratio above 0.30; or (v) peak-to-peak amplitude above 1500 µV, indicating gross artifact. The high-frequency power ratio was computed as power between 30 and 128 Hz divided by power between 0.5 and 128 Hz, excluding the bands surrounding the mains frequency and its first harmonic (50 and 100 Hz, ±2 Hz) from both terms. Excluding the mains bands prevented persistent rejection of an otherwise usable channel in one participant with substantial line noise. The spectral criterion was combined with an amplitude criterion because high-frequency activity alone frequently reflected physiological muscle activity during wakefulness in otherwise intact channels, and rejecting epochs on this basis alone would have removed genuine wake epochs and potentially inflated sleep efficiency. In contaminated channels, elevated high-frequency ratios occurred during sleep together with amplitudes approximately an order of magnitude larger, supporting the combined criterion.

Epoch-level screening was evaluated in four participants with compromised channels: one whose Fpz electrode detached partway through the night and did not recover, and three whose AF8 recordings showed amplitudes one to two orders of magnitude above the cohort range. In these recordings, staging from epochs retained by the gate agreed with staging from the intact channel in 86–98% of epochs, compared with 6–30% for rejected epochs. This internal comparison supported retaining usable portions of partially compromised channels without excluding entire nights.

For each epoch, the ensemble included predictions only from channels that passed the quality gate. Epochs in which neither channel passed were labeled unscorable and excluded from stage-specific counts and analyses. Their temporal positions were preserved, and their duration remained included in total recording time and in the denominator of sleep efficiency.

The per-epoch quality gate left both channels usable in the large majority of epochs (90.70% of 23,312 epochs), a single channel in 8.80%, and neither channel in 0.50%, so essentially the whole cohort was scorable at the eight-member level and the unscorable fraction is negligible for the macrostructure estimates.

### Supplementary Methods S2.

#### Event-related artifact rejection

Eligible stimulation and sham events were screened for artifacts within −3 to +3 s of each marker. Screening assessed four signal properties: root-mean-square amplitude in the 20–45 Hz band, the largest absolute difference between consecutive samples, root-mean-square amplitude above 55 Hz, and the proportion of flat steps between consecutive samples. Band-limited measures were computed from the continuously filtered EEG before extracting the artifact-screening windows.

For the first three measures, adaptive thresholds were calculated as each participant’s median plus five scaled median absolute deviations, with a lower bound at the median of the individual thresholds across participants and an upper bound at the $99.5^{th}$ percentile of the pooled observations. Thresholds were estimated separately for the stimulation and sham conditions. Events were rejected if any of these three measures exceeded its threshold or if more than 50% of consecutive sample differences were zero.
